# p21-driven Tert expression induces sex-specific obesity and liver feminization in aged mice

**DOI:** 10.64898/2026.12.02.770924

**Authors:** Laura Braud, Julien Vernerey, Eleni Siopi, Maxim Pyatkov, Zdenka Bartosova, Per Bruheim, Miranda Bueno-Arribas, Michel Leibovici, Franck Oury, David J. Waxman, Vincent Géli

## Abstract

Telomerase re-expression can alleviate age- and obesity-associated tissue dysfunction, but its metabolic consequences may depend on biological context. We examined male and female mice expressing the catalytic subunit of telomerase (Tert) from the Cdkn1a/p21 locus (p21^+/Tert^) during aging on a standard chow diet. Increased adiposity developed in male but not female p21^+/Tert^ mice from around nine months of age; hepatic steatosis was present in both sexes but was markedly more pronounced in males. Metabolic-cage measurements in males identified increased food and water intake, particularly during the early dark phase, and hepatic lipid profiling showed triglyceride accumulation and altered fatty acid composition. RNA sequencing revealed a predominantly male transcriptional response, including repression of many male-biased genes and induction of female-biased genes, consistent with partial hepatic feminization. These changes coincided with repression of a GH-STAT5B-associated male gene program and induction of lipogenic, lipid-handling, and clock-associated transcripts. Bisulfite sequencing identified differential methylation at TSS-associated regions and increased methylation at *Mup* loci. Together, these findings reveal a sex-specific metabolic phenotype and hepatic transcriptomic and epigenetic response to p21-driven Tert expression, characterized by increased food intake, deregulation of circadian genes, and feminization of the male liver transcriptome.

## Introduction

Telomeres are nucleoprotein structures containing repetitive DNA sequences that are folded into a particular chromatin structure, organized by specific DNA-protein interactions including an end-protective protein complex named shelterin (de Lange 2018). In most somatic cells, telomerase activity is low and insufficient to fully compensate for telomeric DNA loss. As a result, telomeres progressively erode and eventually reach a critically short length, triggering a DNA damage response and inducing cellular senescence through the p21Cdkn1a pathway (Rossiello et al. 2022). Accumulating evidence over the past decade has established senescent cell burden as a major contributor to organismal aging (B. Wang et al. 2024). In mouse models, genetic inactivation of telomerase accelerates aging-associated phenotypes, associated with stem cell depletion, exhaustion of proliferative capacity, tissue degeneration, and reduced lifespan (Jones-Weinert et al. 2025). Notably, degenerative phenotypes can be reversed by restoring expression of the telomerase catalytic subunit (Jaskelioff et al. 2011). Together, these findings have motivated the development of telomere-based regenerative strategies aimed at establishing proof of concept for curative and disease-modifying therapies, particularly for age-related chronic disorders (Martínez et Blasco 2017).

p21 functions as a cyclin-dependent kinase (CDK) inhibitor that associates with multiple CDK-cyclin complexes, displaying highest affinity for CDK4 and CDK2, which govern the G1/S cell-cycle transition (Engeland 2022). In response to telomere attrition, genotoxic stress, and oxidative damage, p53-dependent upregulation of p21 is widely considered the primary trigger of replicative senescence (Herbig et al. 2004). Importantly, p21 expression is not regulated exclusively by p53 but is also controlled by several additional transcription factors, including E2F1, STAT3, and MYC, key regulators of cell proliferation and survival (Abbas et Dutta 2009). This multilayered regulation suggests that p21 functions as a feedback signal in response to deregulated proliferative cues. Notably, p21 is also expressed during mouse embryonic development as part of a programmed senescence process driven by the TGF-β/SMAD and FOXO signaling pathways (Muñoz-Espín et al. 2013; Storer et al. 2013). Beyond its role in replicative senescence, p21 together with other CDK inhibitors acts as a molecular switch governing stem cell exit from quiescence, a process essential for the long-term maintenance of adult stem cell compartments (Cheng et al. 2000; Kippin et al. 2005). Collectively, these findings underscore the pivotal role of p21 not only in the induction of replicative senescence, but also in the temporal coordination of stem cell self-renewal and expansion.

We generated a mouse model that expresses the catalytic subunit of telomerase (Tert) under the control of the p21 promoter (Lipskaia et al. 2024; Braud et al. 2025). Because lung disease is a major clinical manifestation of telomere dysfunction, we initially examined the effects of Tert expression in aging lungs (Lipskaia et al. 2024). We found that Tert reduced the age-related accumulation of senescent cells, many of them endothelial cells, and promoted proliferation of CD34+ endothelial progenitor cells. These findings suggested that sustained CD34+ cell proliferation preserves capillary density and protects against age-related lung dysfunction (Lipskaia et al. 2024). We further reported that p21-driven Tert expression ameliorates obesity-associated metabolic dysfunction. Tert expression reduced p21 levels, limited the accumulation of critically short telomeres, and attenuated senescence in adipose tissue cells (Braud et al. 2025). In obese mice, such Tert expression also decreased oxidative DNA damage and p21 levels, alleviated senescence in adipocyte stem/progenitor cells (ASPCs), and promoted ASPC proliferation and differentiation, thereby preserving a functional adipocyte precursor pool (Braud et al. 2025). These findings are consistent with earlier reports demonstrating that Tert inactivation in mouse adipose progenitor cells induces telomere dysfunction and senescence, ultimately leading to adipocyte hypertrophy, inflammation, fibrosis, and systemic insulin resistance (Gao et al. 2020).

We recently reported that by 18-20 months of age, ∼15% of p21^+/Tert^ mice developed liver tumors, predominantly hepatocellular carcinoma (HCC), harboring mutations and chromosomal alterations commonly found in human HCC (Braud et al. 2026). These tumors showed suppression of gluconeogenic genes together with activation of NRF2 target genes. Notably, the loss of FBP1 expression and induction of NRF2 signaling in male p21+/Tert HCC recapitulated molecular changes observed in premalignant hepatocytes during progression from metabolic dysfunction-associated steatohepatitis (MASH) to HCC (Gu et al. 2025).

In this study, we found that male, but not female, p21^+/Tert^ mice fed a standard diet developed obesity by 9 months of age, characterized by increased perigonadal and subcutaneous (inguinal) adipose tissue mass and hepatic steatosis. We investigated the effects of p21 promoter-dependent Tert expression in the liver. Our results show that obesity in aged male p21^+/Tert^ mice is associated with hepatic steatosis, altered feeding behavior, feminization of male liver gene expression, and hepatic gene hypermethylation. The concurrent emergence of liver feminization, induction of lipogenic gene expression, and altered expression of circadian genes indicates that Tert expression in p21-positive cells alters hepatic metabolic and temporal transcriptional programs in a sex-dependent manner.

## Materials and Methods

### Animals

WT (C57BL/6N), p21^+/-^ (C57BL/6J), and p21^+/Tert^ (C57BL/6N) mice were housed under controlled conditions of temperature (21±1°C), hygrometry (60±10%) and lighting (12 h light/12 h dark; lights on at [specify time, to define ZT0]) (Lipskaia et al. 2024). Animals were acclimatized in the laboratory for one week before the start of the experiments. Mice were fed standard diet SD (A04, SAFE Diet, Augy, France). All animals received care according to institutional guidelines, and all experiments were approved by the Institutional Ethics committee number 16, Paris, France (licence number 16-090). During follow-up, mice underwent body-weight and metabolic assessments. The mice were euthanized between 11:00 and 12:00; their organs and blood were collected and processed for further analysis.

### Histology and immunohistochemistry

Fresh liver was fixed in 10% phosphate-buffered formalin overnight. Paraffin wax sections of 5 µm were cut and stained. Haematoxylin-eosin-stained images from mice were analyzed using Adiposoft software.

### Indirect calorimetry measurements

Indirect calorimetry was performed using automated metabolic cages (Labmaster, TSE Systems GmbH, Bad Homburg, Germany). Mice were individually housed in automated cages including bedding and food and water ad libitum. Food and drink consumption was measured by highly sensitive sensors for automated online measurements located in the feeding and water ports. O_2_ consumption and CO2 production, respiratory exchange ratio (RER = VCO_2_/_VO2_) and locomotor activity were also measured. O_2_ and CO_2_ volumes were measured at the inlet ports of each cage through which a predetermined airflow is ventilated (0.4 L min−1) and compared regularly with a reference empty cage. Ambulatory activity was measured with the help of an infrared light beam-based activity monitoring system. Parameters were recorded every 5 min throughout the experiment. Data analysis was performed using extracted raw values of V̇O_2_ consumed (expressed in mL h−1), V̇CO_2_ production (expressed in mL h−1), food intake (g/g of body weight) and drink (mL/g of body weight).

### RNA sequencing library preparation and sequencing

RNA sequencing was performed by Novogene Company (Cambridge, UK). RNA integrity was assessed using the RNA Nano 6000 Assay Kit on the Agilent Bioanalyzer 2100 system (Agilent Technologies, CA, USA). Total RNA served as input for library preparation using mRNA purified from total RNA using poly-T oligo-attached magnetic beads. Fragmentation was carried out using divalent cations at elevated temperature in First Strand Synthesis Reaction Buffer (5X). First-strand cDNA was synthesized using random hexamer primers and M-MuLV Reverse Transcriptase (RNase H-). Second-strand cDNA synthesis followed using DNA Polymerase I and RNase H. Remaining overhangs were converted to blunt ends via exonuclease/polymerase treatment. After 3′ end adenylation, adapters with hairpin-loop structures were ligated. cDNA fragments within the 370–420 bp range were size-selected using the AMPure XP system (Beckman Coulter, Beverly, USA). PCR amplification was performed with Phusion High-Fidelity DNA Polymerase using Universal and Index (X) primers. Final PCR products were purified (AMPure XP system), and library quality was verified on the Agilent Bioanalyzer 2100. Index-coded samples were clustered on a cBot Cluster Generation System using the TruSeq PE Cluster Kit v3-cBot-HS (Illumina) per the manufacturer’s instructions. Sequencing was conducted on the Illumina NovaSeq platform, generating 150 bp paired-end reads. Sequencing quality was assessed using FastQC http://www.bioinformatics.babraham.ac.uk/projects/fastqc/) and aggregated across samples with MultiQC v1.7. Reads with a Phred quality score < 30 were filtered. Clean reads were aligned to a customized mouse mm9 genome using Subread-align (v1.6.4) with default parameters. Post-alignment, BAM files were processed with SAMtools (v1.9) to retain only high-quality alignments: for paired-end data, only properly paired and concordant alignments were kept (samtools view -bS -f 3 -F 12), while unmapped reads and discordant pairs were excluded (-F 12). The filtered alignments were sorted and indexed (Liao et al. 2013).

### RNA-seq data analysis

Sequencing reads were quantified against a custom mouse transcriptome annotation (Karri et Waxman 2023) comprising RefSeq genes and long non-coding RNA (lncRNA) loci (75,798 probes; platform 04_Mouse_RNA-Seq_76K; mouse genome build mm9) using FeatureCounts, and differential expression analysis was performed with edgeR. Expression intensities were calculated as transcripts per million (TPM) and summarized as arithmetic group means. P-values were adjusted by the Benjamini-Hochberg method, and genes with adjusted p < 0.05 and absolute fold change > 2 were considered differentially expressed. Seven pairwise contrasts were analyzed: (i) male vs female WT; (ii) male vs female p21^+/-^; (iii) male vs female p21^+/Tert^; (iv) male p21^+/Tert^ vs male p21^+/-^; (v) female p21^+/Tert^ vs female p21^+/-^; (vi) male p21^+/Tert^ vs male WT; and (vii) female p21^+/Tert^ vs female WT. Because the p21^+/-^ mice differ from WT and p21^+/Tert^ mice both in p21 gene dosage and in strain background (C57BL/6J vs C57BL/6N), contrasts ii, iv, and v capture strain differences in addition to genotype effects and were interpreted accordingly. Downstream analyses used the filtered set of 6,115 probes (2,513 RefSeq genes and 3,602 lncRNAs) that reached significance in at least one of the seven contrasts.

### Sex-biased gene definition and feminization analysis

Sex-biased genes were defined from the WT male/female contrast (adjusted p < 0.05 and absolute fold change > 2), yielding 1,187 male-biased and 919 female-biased genes. Feminization of male p21^+/Tert^ liver was quantified as the repression of male-biased genes and the induction of female-biased genes relative to male WT liver, and enrichment over the background rate was tested by two-sided Fisher exact tests against all other genes in the filtered dataset. Concordance between the genotype effect and the WT sex-bias axis was assessed by Pearson correlation of log2 fold changes across sex-biased genes. The same approach was applied to female p21+/Tert liver to test for masculinization. Over-representation analysis was performed separately for the up- and down-regulated RefSeq gene lists of each contrast using clusterProfiler with the org.Mm.eg.db annotation, covering Gene Ontology Biological Process, KEGG, and Reactome. The full mouse Entrez gene universe was used as the background, and terms with Benjamini-Hochberg adjusted p < 0.05 were considered significant.

### Statistical analysis of RNA-seq data

RNA-seq statistical testing was performed in edgeR as described above. Enrichment of sex-biased gene classes among differentially expressed genes was assessed by two-sided Fisher exact tests.

Correlations are Pearson coefficients computed on log2 fold changes. Analyses were performed in R and Python; the full per-gene results, gene panels, sex-bias classifications, overlap analyses, and enrichment outputs are provided in the accompanying Excel workbook (sheets 01 to 06; specific tables are cited as sheet NN, Table M).

### Bisulfite Sequencing (BS-seq) Analysis

#### Sequencing data processing and methylation calling

BS-seq was performed on three groups (male WT, male p21^+/Tert^, female WT) with two biological replicates each, using paired-end reads. Read counts, mapping rates and CpG coverage per sample are given in [table to be added]. Bisulfite conversion efficiency was estimated by the sequencing provider from [unmethylated control; confirm] and was ≥ [99.85]% in all samples. Per-lane FASTQ files were merged per sample, and read quality was checked with FastQC and MultiQC. Reads were trimmed with Trim Galore (Krueger et al. 2023) (Phred ≥ 20, automatic adapter removal, default minimum length) and re-checked with FastQC/MultiQC. Reads were aligned to the mouse genome with bwa-meth, which aligns in-silico bisulfite-converted reads with BWA-MEM (Pedersen et al. 2014). BWA-MEM reports a single alignment per read, and reads that map equally well to several loci (as expected within the highly similar Mup paralogs) receive a low mapping quality. Only mapped, properly paired reads were kept (samtools -f 3 -F 12), then sorted and indexed. CpG methylation was called with MethylDackel extract (Ryan, 2026) using a minimum mapping quality of 10, which excludes such multi-mapping reads (methylation in the Mup cluster therefore reflects only uniquely mappable reads), with the two strands of each CpG reported separately. CpGs on chromosomes X, Y, M and unplaced/random contigs were removed with bedtools subtract (Quinlan et Hall 2010) before downstream analysis.

#### Differential methylation analysis

Transcription start site (TSS) regions were defined as −2,000 to +500 bp around annotated TSSs ([annotation source/version]). Intragenic regions were defined as gene bodies minus TSS regions, and intergenic regions as the genome outside gene bodies and TSS regions. The UCSC Table Browser (Casper et al. 2026) and a custom script were used to generate the TSS, intragenic and intergenic region templates (masks). Each class was analyzed separately. Analyses were run in R with bsseq and methylSig (Park et al. 2014). CpGs were kept per sample at a coverage of 5 to 500 reads, then pooled into non-overlapping 100-bp windows. For regional analyses, only windows overlapping the feature of interest were tested (outside gene bodies and TSS regions for intergenic), and a window was tested only if it passed the coverage filter in both replicates of each group in the comparison (minimum 2 samples per group). Groups were compared with the methylSig beta-binomial test, with group-specific dispersion estimates. For each window, per-sample methylation was calculated as methylated reads / total reads × 100. Group methylation levels were estimated by the beta-binomial model from the read counts of all samples in the group, and the methylation difference (meth_diff) was defined as the group estimate in Male p21^+/Tert^ minus the group estimate in Male WT, expressed in percentage points. P-values were adjusted with the Benjamini–Hochberg procedure, separately for each feature class and comparison. Differentially methylated regions were defined as windows with p < 0.01 (Table S3); no window reached an FDR below 0.05 after correction across all tested windows. Significant windows were annotated to the nearest gene with HOMER (Heinz et al. 2010), and Gene Ontology Biological Process enrichment was run with g:Profiler. BigWig tracks were produced with deepTools bamCoverage (Ramírez et al. 2016) and UCSC bedGraphToBigWig (Kent et al. 2010).

### Lipid and fatty acid analysis

Liver samples were homogenized using a Precellys Bead homogenizer (Bertin Technologies SAS, Montigny-le-Bretonneux, France) and a chloroform – methanol-water solvent system based on (Bligh et Dyer 1959). The lipid extract was either directly analysed for global lipid profiling or hydrolysed with methanolic potassium hydroxide for quantitative analysis of fatty acid composition in the extract. Both analyses were performed on a UPC2 separation system coupled to a SYNAPT G2-S HDMS mass spectrometer (both Waters, Milford, MA, USA). Complete methods information on data acquisition and analysis can be found in (Bartosova et al. 2021).

## Results

### p21^+/Tert^ mice develop age-associated overweight and hepatic steatosis in a sex-specific manner

We conducted a comprehensive characterization of a cohort of male and female mice representing three genotypes: wild-type (WT), p21^+/-^, and p21^+/Tert^. Longitudinal analysis of body weight revealed that male p21^+/Tert^ mice, but not female mice of the same genotype, began to exhibit an increase in body weight at 9 months of age when compared with both WT and p21^+/−^ control animals (Figure 1A-B). In contrast, male p21^+/−^ mice did not display any gain of weight relative to WT controls. At 9 months of age, male p21^+/Tert^ mice showed a pronounced trend toward increased body weight (Figure 1C) that was accompanied by an expansion of adipose tissue depots. This included an increase in perigonadal adipose tissue (Figure 1E) and subcutaneous depots (Figure 1F), as well as an increase in brown adipose tissue (BAT) (Figure 1G). Notably, BAT from male p21^+/Tert^ mice exhibited morphological features consistent with tissue whitening (Suppl Fig. 1A). In contrast, female p21^+/Tert^ mice exhibited adipose tissue and body weight profiles that closely resembled those of female WT controls, with no significant differences detected (Figure 1C, E-H).

**Figure 1.**
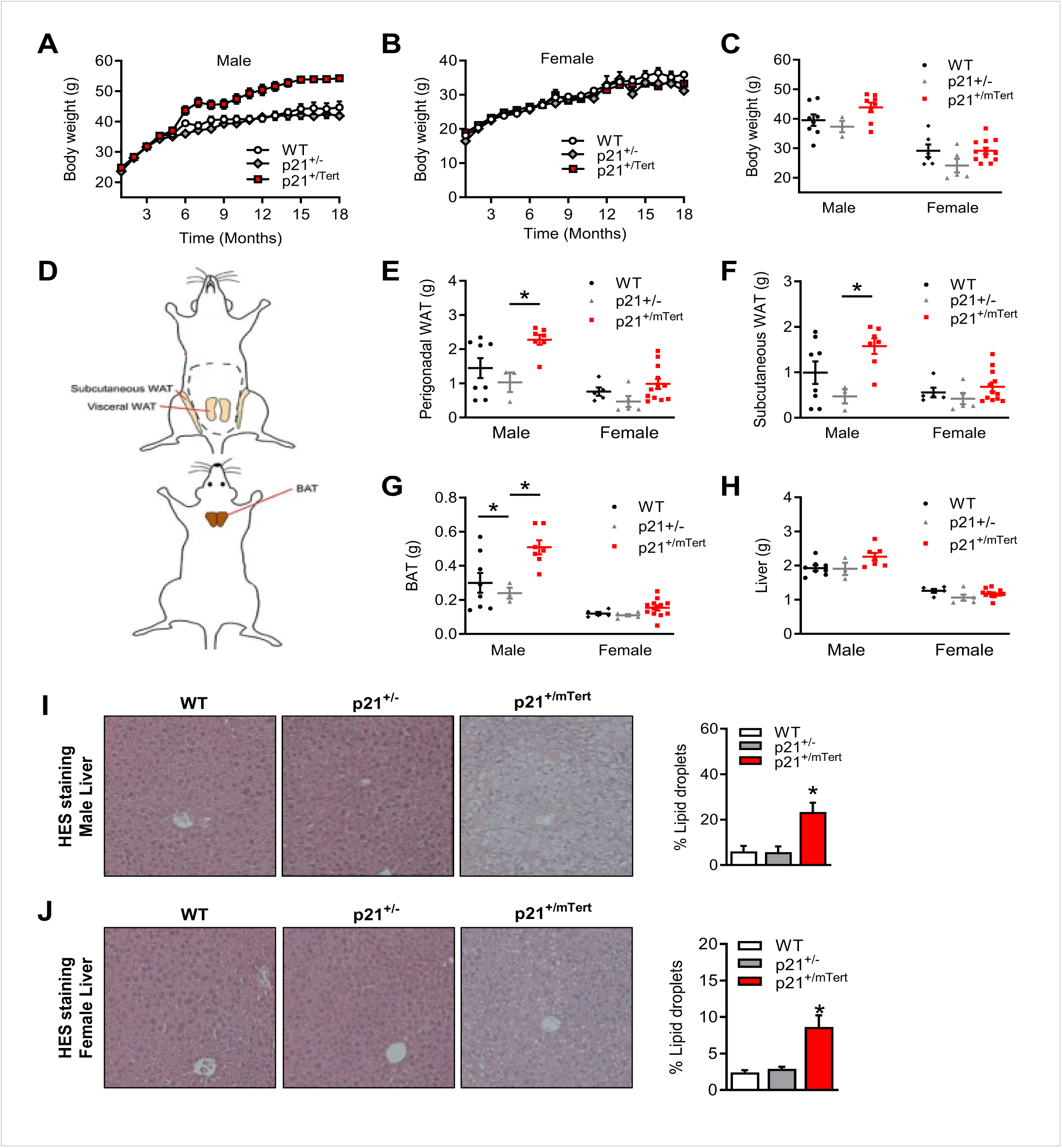
Sex-specific development of age-related overweight and hepatic steatosis in p21^⁺/Tert^ mice. **A and B. Kinetics of body weight gain in male (A) and female (B) WT, p21^+/-^, and p21^+/Tert^ mice** **C.** Body weight at 9 months of age in the indicated male and female mice **D.** Schematic illustration of subcutaneous white adipose tissue (WAT), visceral WAT, and brown adipose tissue (BAT). **E, F, G, H.** Weight of perigonadal WAT, subcutaneous WAT, BAT, and liver at 9 months of age in the indicated male and female mice. **I.** Hematoxylin and eosin (H&E) staining of livers from 9-month-old male WT, p21⁺/−, and p21⁺/Tert mice, and quantification of lipid droplets. **J.** Same as I in female mice. Data are mean +/- SEM; n is given in the Methods. Asterisks denote significance in the indicated pairwise comparison (* p < 0.05; ** p < 0.01); ns, not significant.

Given the significant increase in adiposity observed in male p21^+/Tert^ mice, we proceeded to examine liver morphology in both male and female groups. We found that liver weight tended to be higher in male p21^+/Tert^ mice when compared to WT and p21^+/-^ controls, whereas no such difference was apparent in female mice across the genotypes (Figure 1H). Furthermore, male p21^+/Tert^ mice showed a significant increase in hepatic lipid droplet content (Figure 1I). A significant but smaller increase was also detected in female p21^+/Tert^ mice (Figure 1J), indicating that hepatic steatosis develops in both sexes but is more pronounced in males.

### Male p21⁺/Tert mice exhibit increased food and water intake during the active phase

To understand why male p21^+/Tert^ mice become obese, we analyzed the behavior of 10-month-old p21^⁺/Tert^ male mice using metabolic cages. This approach enabled comprehensive assessment of metabolic and physiological parameters, including food and water intake, respiratory exchange ratio (RER), and locomotor activity. WT and p21^+/Tert^ mice were housed individually in metabolic cages on a 12:12 h light/dark cycle. Metabolic parameters were recorded continuously across the circadian cycle and analyzed according to Zeitgeber time (Figure 2A). Metabolic cage analyses across the light-dark cycle revealed a robust alteration of energy balance in p21^+/Tert^ mice (Figure 2). More precisely, total food and water intake were significantly increased in p21^+/Tert^ mice compared to WT, with significant differences across the dark (active) phase (Zeitgeber time ZT12-ZT20) and the largest increase at its onset (ZT12-ZT16) (Figure 2B, C). Locomotor activity was not significantly different between WT and p21^+/Tert^ mice (Figure 2D), providing no evidence that increased locomotor activity accounts for the difference in intake. Indirect calorimetry further showed a trend toward higher RER values in p21^+/Tert^ mice, particularly during the dark phase, consistent with a shift toward greater carbohydrate utilization (Figure 2E). Together, these findings indicate a dysregulation of energy homeostasis characterized by increased intake and altered substrate preference, occurring independently of changes in physical activity and aligned with the circadian rhythm of feeding behavior. These results indicate that increased food intake is a likely contributor to the obesity of p21^+/Tert^ mice, a difference that becomes apparent around 9 months of age.

**Figure 2.**
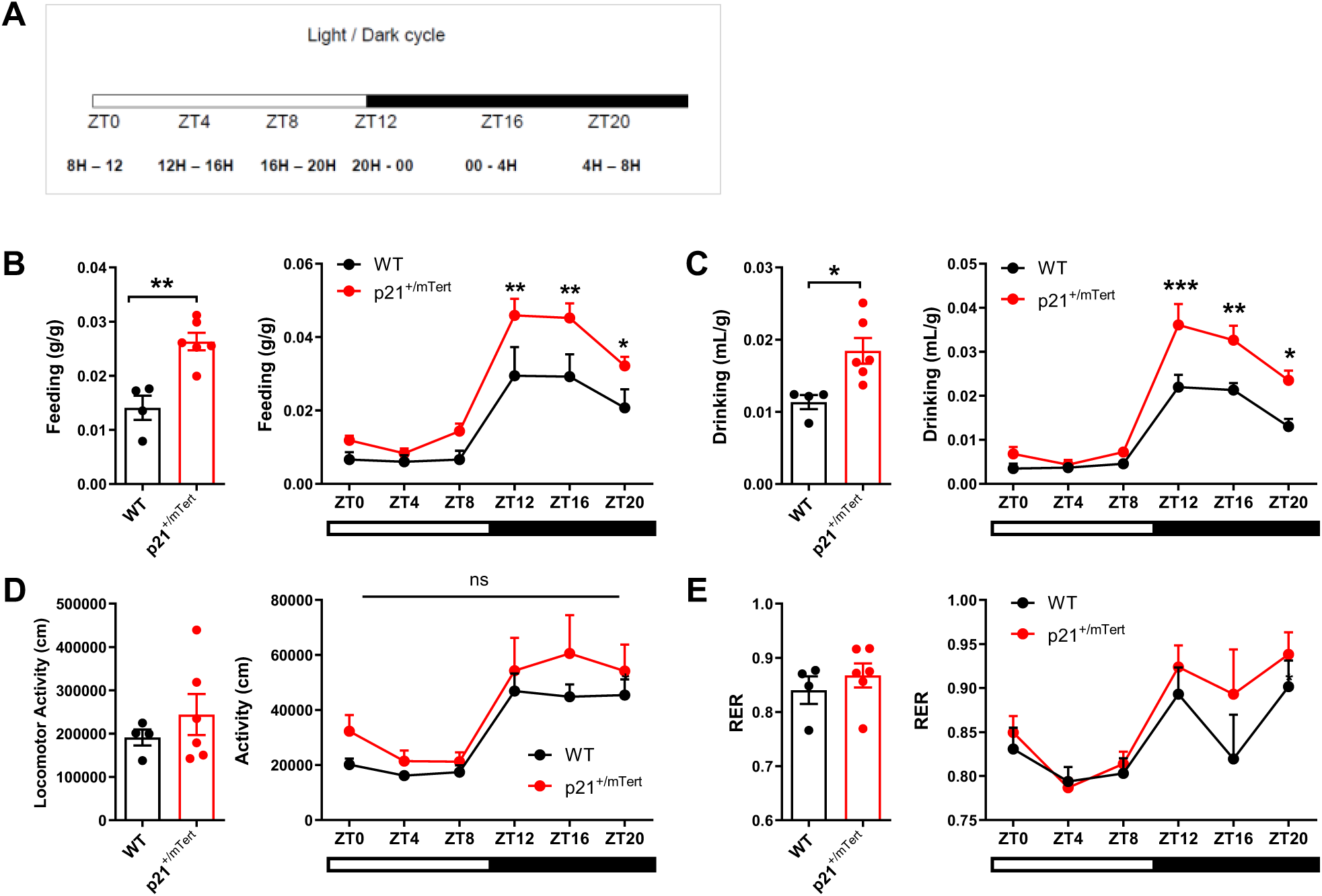
Male p21^⁺/Tert^ mice display elevated active-phase food and water intake. A. Representation of Zeitgeber time. B. Food consumption, shown as average and as a function of Zeitgeber time. C. Water consumption, average and as a function of Zeitgeber time. D. Locomotor activity, average and as a function of Zeitgeber time. E. **Respiratory exchange ratio (RER = VCO**_2_/VO_2_), average and as a function of Zeitgeber time. Data are mean +/- SEM; n per group and the statistical test are given in the Methods. * p < 0.05; ** p < 0.01; *** p < 0.001; ns, not significant.

### Male p21+/Tert livers exhibit accumulation of triglycerides predominantly containing C16- and C18 fatty acid chains

Given the accumulation of lipid droplets mainly in the liver of 9-month-old male p21^+/Tert^ mice, we performed comprehensive lipid profiling of liver samples from male and female WT, p21^+/-^, and p21^+/Tert^ mice (See Methods, Table S1) (males: n = 8 WT, 3 p21^+/-^, 8 p21^+/Tert^; females: n = 6 WT, 5 p21^+/-^, 12 p21^+/Tert^). Principal component analysis (PCA) of liver lipid profiles revealed sex-specific patterns of separation (Suppl Fig. 2). Notably, male mice exhibited a greater distinction and dispersion between WT and p21^+/Tert^ mice, suggesting a stronger impact of conditional Tert expression on hepatic lipid metabolism, consistent with the higher levels of liver steatosis observed in males. We further analyzed the lipid classes in the groups of male mice. Triglycerides (TGs) that constituted the most abundant lipid class in the liver were increased ∼3-fold on average in male p21^+/Tert^ mice compared with WT controls (Figure 3A, Table S1). In contrast, major phospholipid classes, including phosphatidylglycerol (PG), phosphatidylethanolamine (PE), phosphatidylcholine (PC), and lysophosphatidylcholine (LPC), did not differ significantly across genotypes. Diacylglycerols (DGs) showed only a modest increase in p21^+/Tert^ livers. Together, these data indicate that p21-driven Tert expression preferentially promotes the accumulation of neutral lipids in the liver, a lipid signature characteristic of hepatic steatosis.

**Figure 3.**
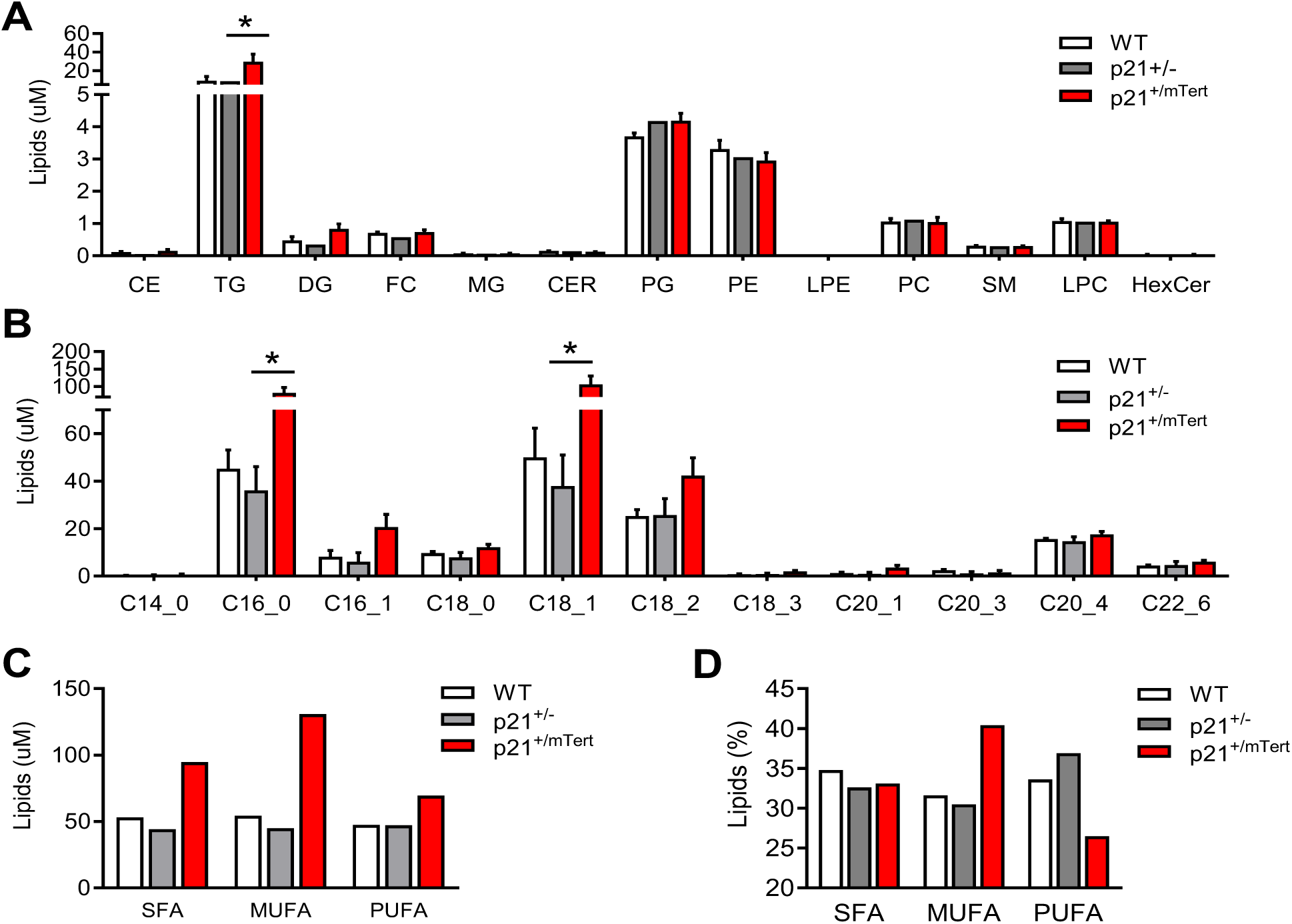
Male p21^⁺/Tert^ livers exhibit increased triglyceride species containing predominantly C16 and C18 fatty acid chains. **A.** Lipid composition of the liver. **B.** Fatty acid composition of the liver, determined after hydrolysis of the lipid extract. **C.** Concentrations of saturated (SFA), monounsaturated (MUFA), and polyunsaturated (PUFA) fatty acids in the liver (micromolar). **D.** Relative proportions of saturated (SFA), monounsaturated (MUFA), and polyunsaturated (PUFA) fatty acids in the liver (% of total).

To further accurately assess triglyceride (TG) content in the liver samples, we performed lipid profiling using a UPC²-MS–based method. In this approach, we measured the total peak area of TGs and normalized the values to a suitable internal standard, which allowed us to quantify TGs in the liver samples (mg TGs/g liver). This analysis revealed that male p21^+/Tert^ livers accumulate triglycerides enriched in C16- and C18-containing fatty acids (Figure 3B, Table S1), a lipid signature compatible with increased de novo lipogenesis and/or altered fatty acid uptake, esterification, or turnover. Consistent with this, the absolute concentrations of all three fatty acid classes - saturated (SFA), monounsaturated (MUFA), and polyunsaturated (PUFA) fatty acids - were increased in p21^+/Tert^ livers (Figure 3C, Table S1). However, when expressed as relative lipid composition, the relative proportion of MUFA was increased, with a corresponding decrease in the relative proportion of PUFA, indicating a shift toward monounsaturated fatty acid enrichment (Figure 3D, Table S1).

### Male p21⁺/Tert mice exhibit feminization of liver gene expression

To define the hepatic transcriptional program associated with the sex-specific obesity and steatosis phenotype of p21^+/Tert^ mice, we performed RNA-seq on livers of 9-month-old male and female WT, p21^+/-^, and p21^+/Tert^ mice. A total of 6,115 transcripts met the differential-expression criteria in at least one contrast across the 16 liver samples, which are arranged in sex- and genotype-defined groups across seven pairwise contrasts (Suppl Fig. 3, Table S2 *workbook sheet 01*). For clarity, as explained in the limitations section at the end of the manuscript, we focused our analysis on four pairwise contrasts, comparing male and female WT mice with male and female p21^+/Tert^ mice (Figure 4A, Table S2 *workbook sheet 01*). WT liver showed the expected widespread sexual dimorphism, with 2,106 sex-biased genes (1,187 male-biased and 919 female-biased), providing the baseline for the feminization analyses below. This sexual dimorphism was even more pronounced when male p21^+/Tert^ liver was compared with female p21^+/Tert^ liver, which yielded 1,592 male-biased and 1,329 female-biased genes. The transcriptional response to p21-driven Tert expression was strongly male-predominant: 730 genes were differentially expressed in male p21^+/Tert^ vs WT liver (345 up-regulated, 385 down-regulated), compared with only 164 genes in females (108 up, 56 down), a difference in the number of differentially expressed genes that parallels the male specificity of the obesity and steatosis phenotypes. We note that a difference in the number of significant genes is descriptive and does not by itself constitute a formal test of a sex-by-genotype interaction.

**Figure 4.**
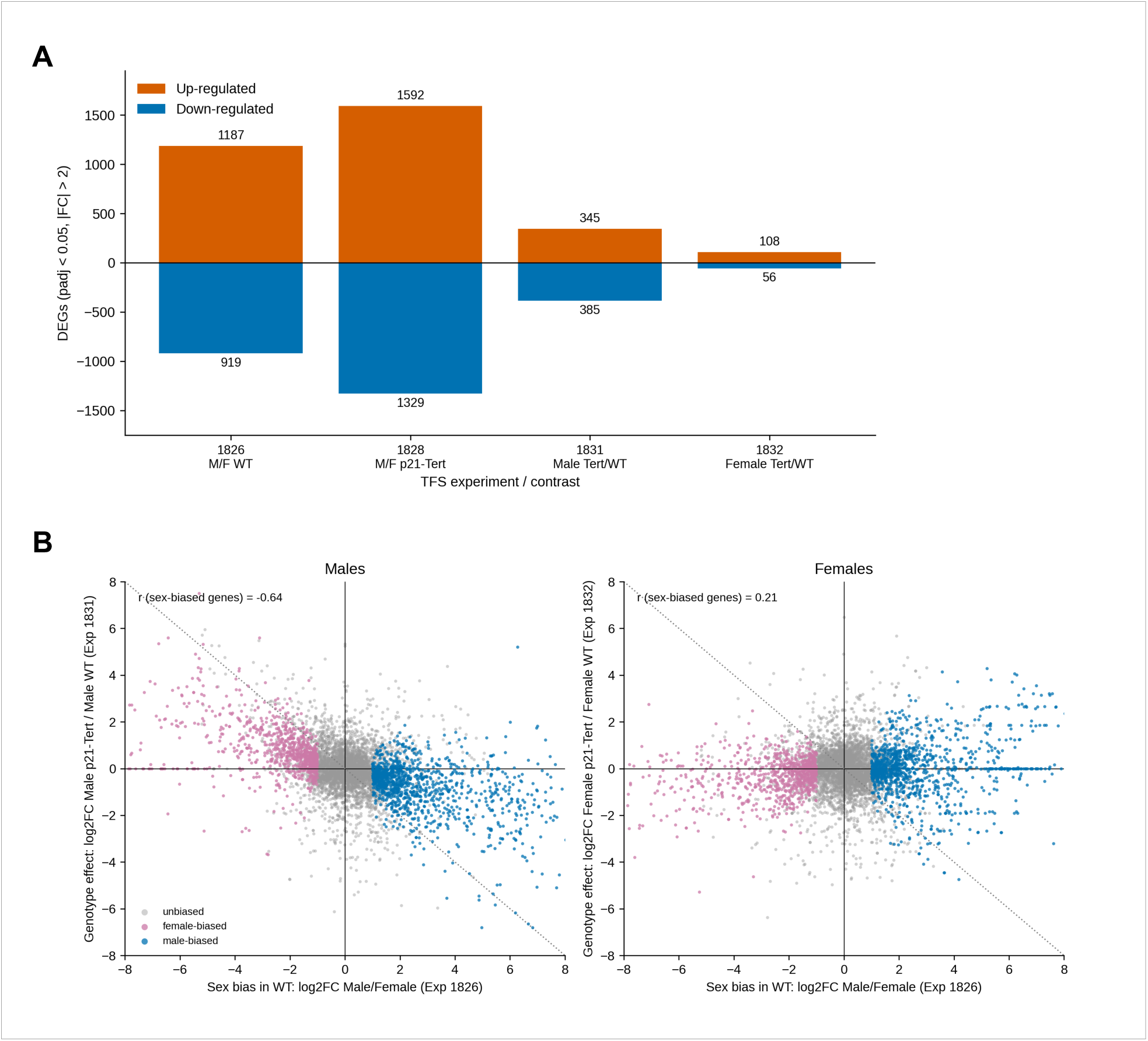
Male p21^⁺/Tert^ mice show a female-like hepatic gene expression profile. Transcriptomic profiles of livers from 9-month-old male and female WT and p21^⁺/Tert^ mice were analyzed. **A.** Differentially expressed genes across the indicated four RNA-seq contrasts. Numbers of up-regulated (orange) and down-regulated (blue) genes in each pairwise contrast at Benjamini-Hochberg adjusted p < 0.05 and absolute fold change > 2. **B.** Male p21^+/Tert^ liver is feminized, while female p21^+/Tert^ liver is not masculinized. The genotype effect (log2 fold change, p21^+/Tert^ vs WT within each sex) is plotted against WT sex bias (log2 fold change, male vs female WT, Exp 1826), for males (left, Exp 1831, male p21^+/Tert^ / male WT) and females (right, Exp 1832, female p21^+/Tert^ / female WT). Points are colored by WT sex-bias class: male-biased (blue), female-biased (pink), and unbiased (grey). The dotted diagonal marks complete reversal of WT sex bias (y = -x). Pearson correlations across sex-biased genes: r = −0.64 in males and r = +0.21 in females.

The male specificity of the phenotype, together with the known control of hepatic sex differences by the temporal pattern of growth hormone (GH) secretion, prompted us to quantify feminization directly. Of the 1,187 male-biased genes defined in WT liver, 210 (18%) were significantly repressed in male p21^+/Tert^ vs WT liver, and of the 919 female-biased genes, 129 (14%) were significantly induced (Figure 4B left panel, Table S2, *workbook sheet 03, Tables 2 and 3*). Both shifts far exceeded the background rates among genes without sex bias (5.1% up, 4.2% down), with Fisher exact odds ratios of 5.8 (p = 2.8e-57) for repression of male-biased genes and 3.8 (p = 3.9e-26) for induction of female-biased genes. Across all sex-biased genes, the effect of the transgene in males anticorrelated with the WT sex-bias axis (Pearson r = −0.64), and this anticorrelation persisted within the male-biased (r = −0.39) and female-biased (r = −0.30) classes separately, indicating a graded shift of the male liver transcriptome toward the female pattern rather than an effect confined to the most dimorphic genes. In contrast, female p21^+/Tert^ liver showed no masculinization: only 1.7% of male-biased genes were induced and 1.1% of female-biased genes were repressed relative to female WT, rates at the background level (Figure 4B right panel, Table S2 *workbook sheet 03, Tables 2 and 3*). The 339 genes comprising the feminization set (210 repressed male-biased and 129 induced female-biased genes) are listed in Table S2 (*workbook sheet 03, Table 4*). Suppl Fig. 4 provides a genome-wide overview of the magnitude of genotype-related effects in males and females.

### p21-driven Tert expression represses the GH-STAT5B male gene module and induces lipogenic, PPARalpha, and circadian programs

Inspection of curated gene panels resolved the male p21^+/Tert^ response into coherent regulatory programs (Figure 5A). Of 25 genes in the curated GH-STAT5B-dependent panel, 17 were significantly down-regulated in male p21^+/Tert^ vs WT liver, and none were up-regulated (Figure 5A). These include 13 Mup genes of the chromosome 4 cluster (Mup1, Mup2, Mup7, Mup9, Mup11, Mup12, Mup13, Mup14, Mup15, Mup16, Mup17, Mup19, and Mup20; fold changes −2.5 to −10.7), as well as Hsd3b5 (−4.1-fold), Cyp7b1 (−2.7-fold), Ces4a (−3.0-fold), and Socs2 (−2.9-fold). A fourteenth cluster member, Mup18, was also significantly repressed (−2.9-fold, adjusted p = 0.035) but is not represented in the curated panel of Figure 5A. Cish, another STAT5 target, was repressed 7.1-fold in the male p21^+/Tert^ vs p21^+/-^ comparison, a contrast that also carries a strain-background difference (see Limitations). Egfr, a male-biased GH-regulated gene, was reduced 2.1-fold. Despite this repression, Mup genes remained strongly male-biased in p21+/Tert liver (for example, Mup7 was 298-fold male-biased in WT and remained markedly male-biased), indicating partial repression rather than abolition of the male pattern. Conversely, female-biased xenobiotic metabolism genes were induced in male p21+/Tert liver, including Cyp2c38 (3.7-fold), Cyp2c39 (3.1-fold), Mgst3 (2.3-fold), and Abcc4 (2.2-fold); the highly female-biased genes Cyp2b9, Cyp2b10, Cyp2b13, and Cyp2a4 were induced 2.6- to 6.9-fold but did not reach significance at n = 3 in the p21^+/Tert^/WT contrast.

**Figure 5.**
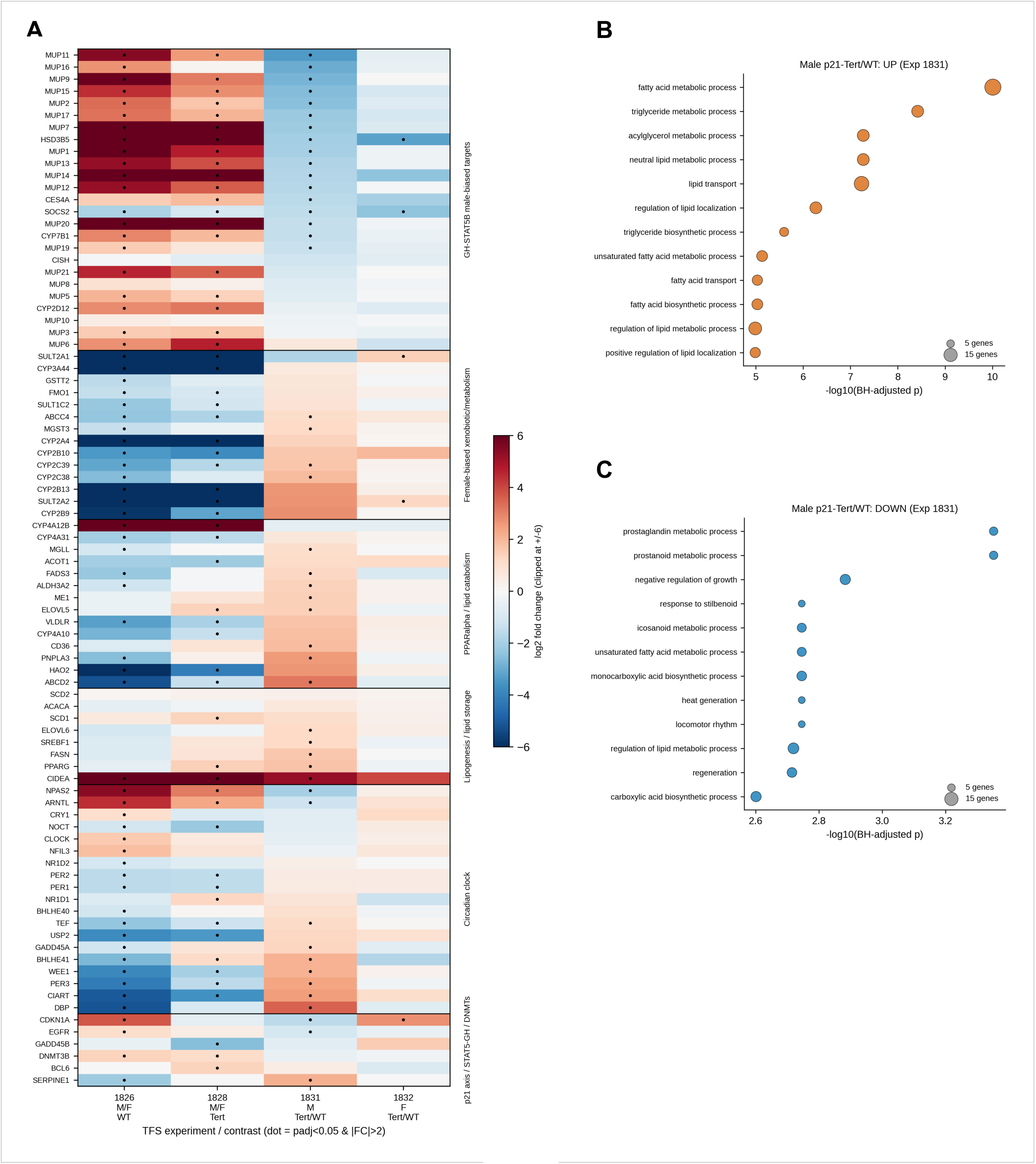
p21-driven Tert expression represses the GH-STAT5B male gene module and induces lipogenic, PPARα, and circadian program. **A.** Curated gene panels resolve the male p21^+/Tert^ response into coherent regulatory programs. Heatmap of log2 fold changes (clipped at +/-6) across four contrasts (Exp 1826, 1828, 1831, and 1832) for six curated panels: GH-STAT5B male-biased targets; female-biased xenobiotic and drug-metabolism genes; PPARalpha and lipid catabolism; lipogenesis and lipid storage; circadian clock; and the p21 axis, STAT5-GH signaling machinery, and DNA methyltransferases. Dots mark statistical significance (adjusted p < 0.05 and absolute fold change > 2). **B and C.** Enriched biological processes among male p21^+/Tert^ vs WT differentially expressed genes. Over-representation analysis (clusterProfiler, GO Biological Process; background, full mouse Entrez universe) of up-regulated (Top, orange) and down-regulated (Bottom, blue) RefSeq genes from Exp 1831 (Male p21^+/Tert^ / Male WT). Dot position gives -log10(Benjamini-Hochberg adjusted p); dot size gives the number of differentially expressed genes in the term.

Consistent with the hepatic triglyceride accumulation, the lipogenesis and lipid-storage panel was coordinately induced (5 of the 8 panel genes present in the filtered dataset were significant, none repressed): Cidec (37-fold), Pparg (3.2-fold), Fasn (3.0-fold), Srebf1 (2.3-fold), and Elovl6 (2.3-fold) (Figure 5A). In addition, Cidec, which encodes a related lipid-droplet protein, was the most significantly changed gene of the entire male p21^+/Tert^ vs WT contrast (8.1-fold, adjusted p = 4.4e-37). Genes of the PPARalpha-regulated fatty acid oxidation and lipid-handling network were also induced (8 of the 14 panel genes present in the filtered dataset were significant, none repressed), including Abcd2 (9.1-fold), Pnpla3 (5.9-fold), Cd36 (3.6-fold), Me1 (2.7-fold), Elovl5 (2.7-fold), Aldh3a2 (2.6-fold), Fads3 (2.4-fold), and Mgll (2.1-fold). Co-induction of lipogenic and fatty acid catabolic genes is characteristic of a liver undergoing both increased lipid synthesis and compensatory lipid handling, and matches the accumulation of C16- and C18-containing triglycerides observed in the lipidomic analysis.

Nine of 19 core clock and clock-output genes were differentially expressed in male p21+/Tert liver (Figure 5A). The clock-output regulators Dbp (11.7-fold), Ciart (5.6-fold), Tef (2.2-fold), and Bhlhe41 (4.2-fold), the clock gene Per3 (5.2-fold), and the circadian-controlled checkpoint genes Wee1 (4.3-fold) and Gadd45a (2.5-fold) were induced, whereas the core activators Arntl (Bmal1; −2.4-fold) and Npas2 (−4.0-fold) were repressed. Clock (−1.5-fold, adjusted p = 0.13), Cry1 (−1.6-fold, adjusted p = 0.24), and Nr1d1 (1.7-fold, adjusted p = 0.003) changed in the same directions as in our prior analysis; Nr1d1 did not pass the twofold cutoff used here, whereas Clock and Cry1 met neither the fold-change nor the significance threshold. Notably, all seven induced genes (Dbp, Ciart, Tef, Bhlhe41, Per3, Wee1, and Gadd45a) are female-biased in WT liver, and both repressed genes (Arntl and Npas2) are male-biased, so these clock-associated expression changes overlap substantially with liver feminization.

Importantly, Cdkn1a (p21) was strongly male-biased in WT liver (13.4-fold higher in males) and was repressed 2.9-fold in male p21+/Tert liver (adjusted p = 2.2e-06), consistent with the down-regulation of endogenous p21 observed in other tissues of this model (Lipskaia et al. 2024; Braud et al. 2025) (Figure 5A). In contrast, Cdkn1a was induced 6.8-fold in female p21+/Tert liver (adjusted p = 0.0015), a sexually antagonistic response that may relate to the protection of females from the metabolic phenotype. Finally, Stat5a, Stat5b, Ghr, Jak2, Igf1, Socs3, Dnmt1, and Dnmt3a were not differentially expressed in any contrast, and Bcl6 and Dnmt3b were unchanged in male p21^+/Tert^ vs WT liver (Table S2 *workbook sheet 01*). Thus, neither the repression of the GH-STAT5B male gene module nor the promoter hypermethylation reported in this model (see further) is explained by differential expression of the corresponding signaling or methyltransferase transcripts.

### Pathway enrichment links p21-driven Tert expression to lipid metabolism, circadian regulation, and steroid and xenobiotic metabolism

Over-representation analysis of the male p21^+/Tert^ vs WT gene sets (Figure 5B, Table S2 *workbook sheet 05*) showed that up-regulated genes were strongly enriched for fatty acid metabolic process (adjusted p = 9.8e-11), triglyceride and neutral lipid metabolism, lipid transport, and triglyceride biosynthesis (Figure 5B), with KEGG enrichment for glycerolipid metabolism, cholesterol metabolism, AMPK signaling, PPAR signaling, and regulation of lipolysis, and Reactome enrichment for fatty acid metabolism and plasma lipoprotein remodeling (Table S2 *workbook sheet 05*). The up-regulated set was also enriched for rhythmic process (adjusted p = 7.6e-05) and circadian rhythm (adjusted p = 2.7e-03), driven by Dbp, Tef, Bhlhe41, Ciart, Per3, Pparg, and Srebf1, among others. Down-regulated genes were enriched for prostanoid, prostaglandin, and icosanoid metabolism and monocarboxylic acid biosynthesis (Figure 5C), with KEGG enrichment for steroid hormone biosynthesis (adjusted p = 4.4e-03), complement and coagulation cascades, and drug metabolism, and Reactome enrichment for biological oxidations, consistent with repression of the male-biased GH-STAT5B target space (Figure 5C). In female p21^+/Tert^ liver, the small up-regulated set (44 RefSeq genes) was dominated by sulfation and alcohol catabolism terms (adjusted p = 4e-12 to 2e-09), driven by Sult1e1 and the Sult2a family, with KEGG enrichment for xenobiotic metabolism by cytochrome P450 and bile secretion (Table S2 *workbook sheet 05*). Thus, the female response amplifies female-biased sulfation pathways rather than masculinizing the liver.

### lncRNAs comprise the majority of differentially expressed genes and feminize in parallel

lncRNAs accounted for 56 to 64% of the differentially expressed genes in every contrast (for example, 417 of 730 DEGs in male p21^+/Tert^ vs WT; Table S2 workbook sheet 01). In WT liver, 1,237 lncRNAs were sex-biased (798 male-biased, 439 female-biased), and these lncRNAs feminized in parallel with protein-coding genes: 136 male-biased lncRNAs were repressed and 66 female-biased lncRNAs were induced in male p21^+/Tert^ liver (Table S2 *workbook sheet 03, Table 5*). The volcano plots in Figure 6A and 6B show the differentially expressed genes in male and female p21^+/Tert^ liver, respectively; lncRNAs are prominent among the most highly regulated transcripts. The largest genotype effect observed in female liver was also a lncRNA (NC_INTER_C5_39937, −679-fold), although such large fold changes at low transcript abundance (maximum group mean 4.4 TPM) should be interpreted with caution (Figure 6B). These findings identify sex-biased and feminized lncRNA expression as a substantial, previously unrecognized layer of the hepatic response in this model.

**Figure 6.**
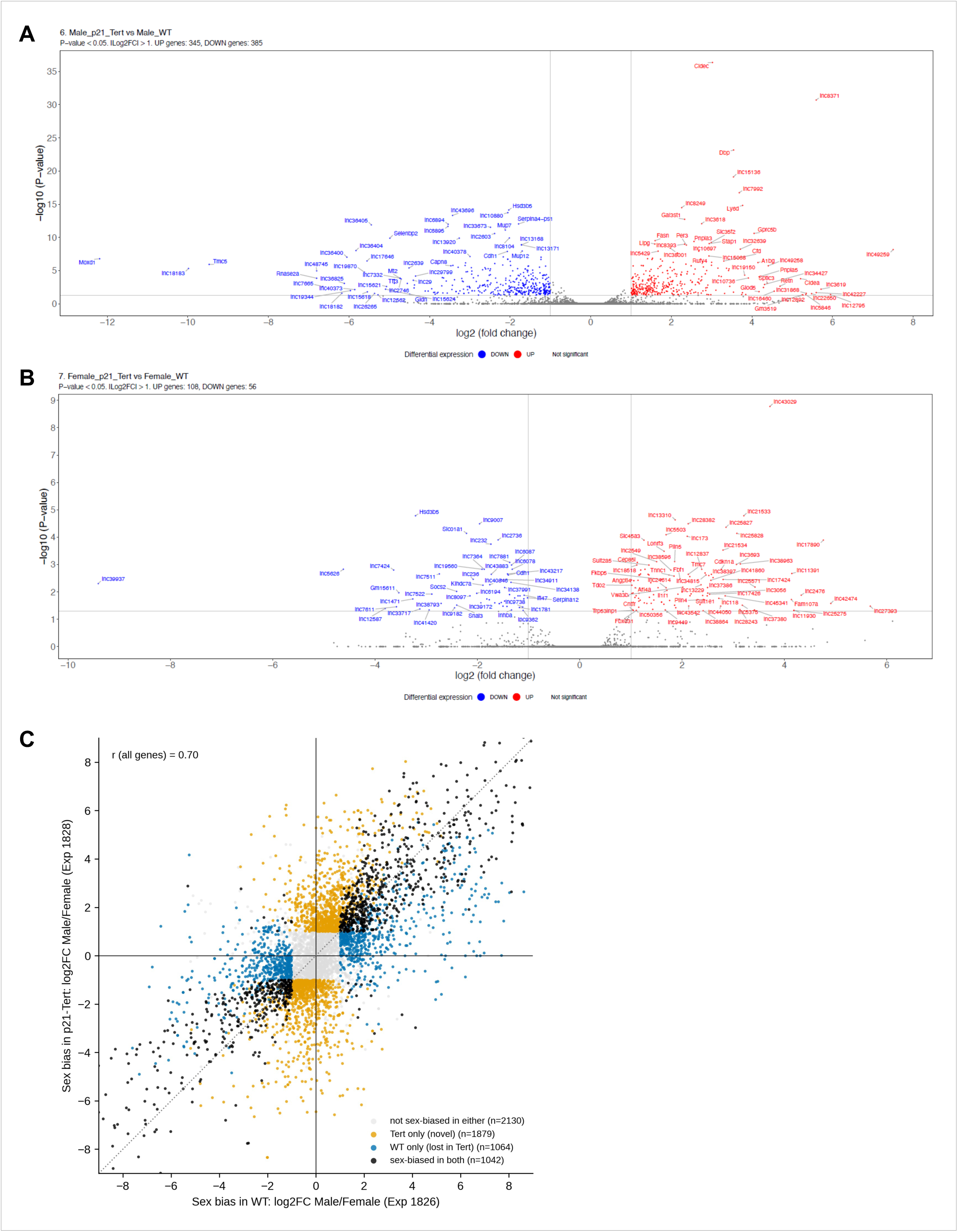
lncRNAs comprise many differentially expressed genes and undergo parallel feminization. **A** and **B.** Volcano plots of differentially expressed genes in p21^+/Tert^ versus WT liver in male (A) and female (B) mice; long non-coding RNAs are prominent among the most highly regulated transcripts. Significance is defined as Benjamini-Hochberg adjusted p < 0.05 and absolute log2 fold change >. **1**. **C** Sexual dimorphism is remodeled in p21^+/Tert^ liver. Sex bias in p21^+/Tert^ liver (log2 fold change, male vs female, Exp 1828) is plotted against sex bias in WT liver (Exp 1826). Colors indicate genes sex-biased in both genotypes (black, n = 1,042), sex-biased in WT only and lost in p21+/Tert (blue, n = 1,064), sex-biased in p21+/Tert only (novel dimorphism, orange, n = 1,879), or not sex-biased in either (grey, n = 2,130). Pearson r across all genes = 0.70; the dotted line marks identity (y = x).

### Sexual dimorphism is remodeled in p21+/Tert liver

Of the 2,106 WT sex-biased genes, 1,042 (49%) retained significant sex bias in p21^+/Tert^ liver, while 1,064 genes no longer met the sex-bias significance criteria (Figure 6C, Table S2 *workbook sheet 03, Tables 1 and 5, and sheet 04*). Loss of statistically significant sex bias coincided with the feminization of male liver for a substantial subset: 125 of the 559 lost male-biased genes were significantly repressed in male p21^+/Tert^ liver, and 89 of the 505 lost female-biased genes were significantly induced. At the same time, 1,879 genes were sex-biased in p21^+/Tert^ but not in WT liver, so that the total number of sex-biased genes in the transgenic (2,921) exceeded that in WT (2,106). Much of this novel dimorphism reflects the sex specificity of the response to the transgene itself, which is associated with additional detectable male-female differences (Figure 6C).

### The Mup cluster exhibits increased DNA methylation in the livers of p21+/Tert male mice

Previous studies have demonstrated that reduced GH-STAT5 signaling increases DNA methylation at distal enhancers of male-biased genes, leading to their downregulation and the indirect upregulation of female-biased genes (Hao et Waxman 2021). To gain deeper insight into transcriptional changes in the livers of p21^⁺/Tert^ mice, we performed genome-wide bisulfite sequencing in male WT, female WT, and male p21^⁺/Tert^ mice, enabling single-base mapping of methylated CpG. Methylation levels were analyzed across the region spanning −2000 to +500 bp relative to the transcription start site (TSS). Within this interval, promoter and 5′UTR regions exhibited the highest levels of methylation, whereas intronic and intergenic regions were comparatively hypomethylated. We identified 343 genes exhibiting increased methylation across this region (Figure 7A, Table S3), whereas 211 genes were found hypomethylated, suggesting that the p21^⁺/Tert^ liver exhibits methylation differences at many TSS-proximal regions (gene-level differential methylation called at p < 0.01; Suppl Fig. 5A). To assess whether differential DNA methylation within the −2000 to +500 bp region surrounding the transcription start site (TSS) was associated with changes in gene expression, we plotted gene expression levels against methylation differences for genes exhibiting >10% differential methylation (p < 0.05). Of the 554 genes displaying differential methylation between WT and p21^+/Tert^ males, 290 also exhibited statistically significant differential expression (Figure 7B). Among hypermethylated genes, 98 were downregulated whereas 56 were upregulated. The latter group includes Cidec, the most strongly induced gene of the male p21^+/Tert^ vs WT contrast. Conversely, among hypomethylated genes, 89 were upregulated and 47 were downregulated (Figure 7B). Together, these findings indicate that DNA methylation within the −2000 to +500 bp region is not uniformly associated with transcriptional repression, suggesting that its effects on gene expression are context dependent.

**Figure 7.**
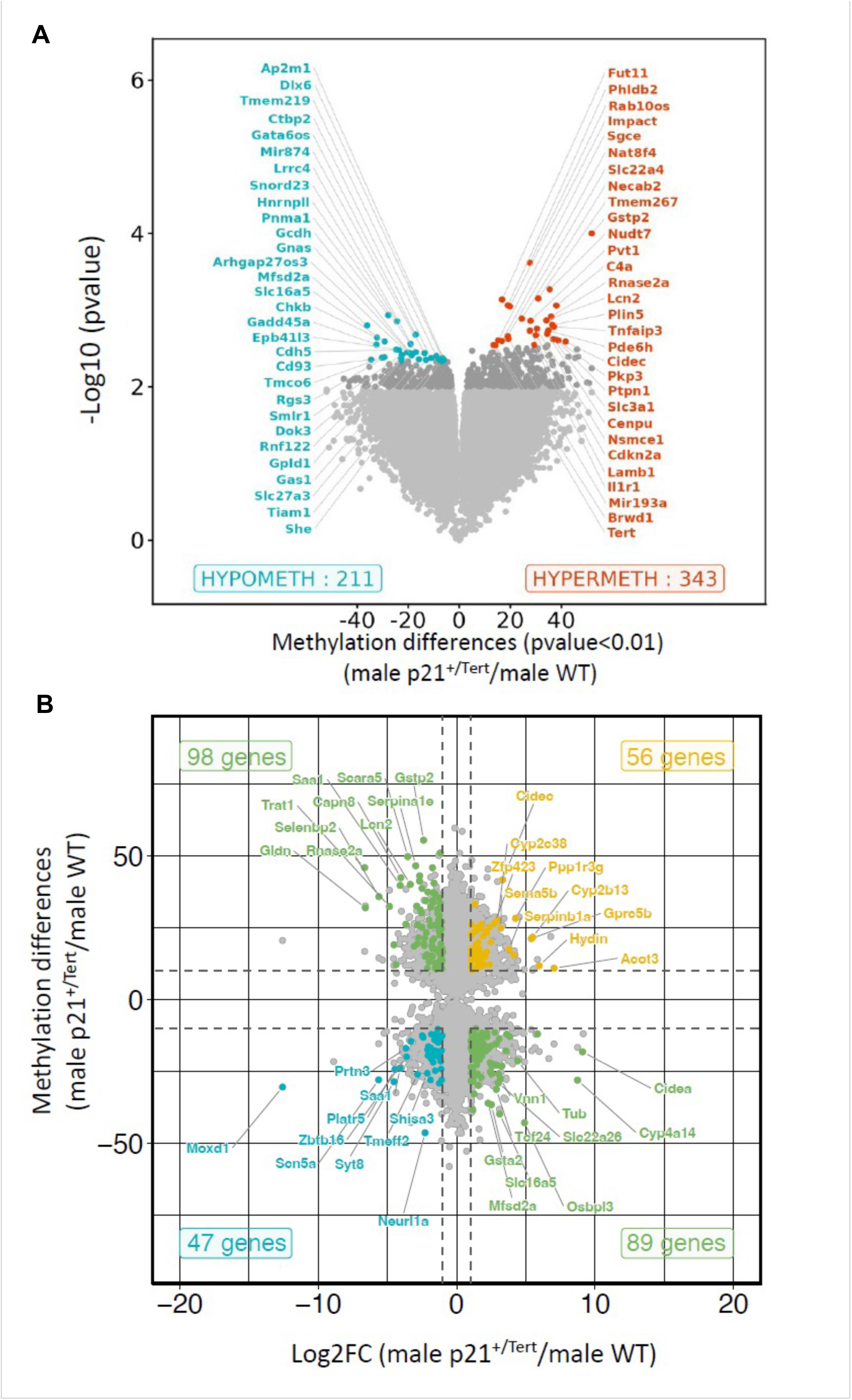
Genome-wide alterations in DNA methylation in p21^⁺/Tert^ livers. **A.** Volcano plots of differentially methylated genes within the −2000 to +500 bp region relative to the TSS. **B.** Gene expression levels were plotted against DNA methylation differences for genes showing greater than 10% differential methylation (p < 0.05) and an absolute log2 fold change (log2FC) greater than 1 in the RNA-seq differential analysis. The top 10 genes within each of the four gene categories are highlighted in color.

As described above, the *Mup* gene cluster on chromosome 4 (Charkoftaki et al. 2019) (Figure 8A) is a well-established example of sexually dimorphic gene expression in the mouse liver, with expression strongly enriched in males under the control of sex-specific growth hormone (GH) signaling (Connerney et al. 2017). We therefore examined the DNA methylation landscape across the Mup gene cluster in WT males, p21^+/Tert^ males, and WT females. Across the cluster, many Mup genes exhibit increased DNA methylation in both p21^+/Tert^ males and WT females relative to WT males. This pattern is illustrated for the Mup1, Mup11, and Mup12 loci, all with positive methylation differences (+21 to +38 points), however without reaching the genome-wide threshold (p<0.01) (Figure 8B-D). For each of these genes, multiple CpG sites located within 5’UTR regions or gene body exhibit higher methylation levels in male p21^+/Tert^ and WT female mice than in WT males.

**Figure 8.**
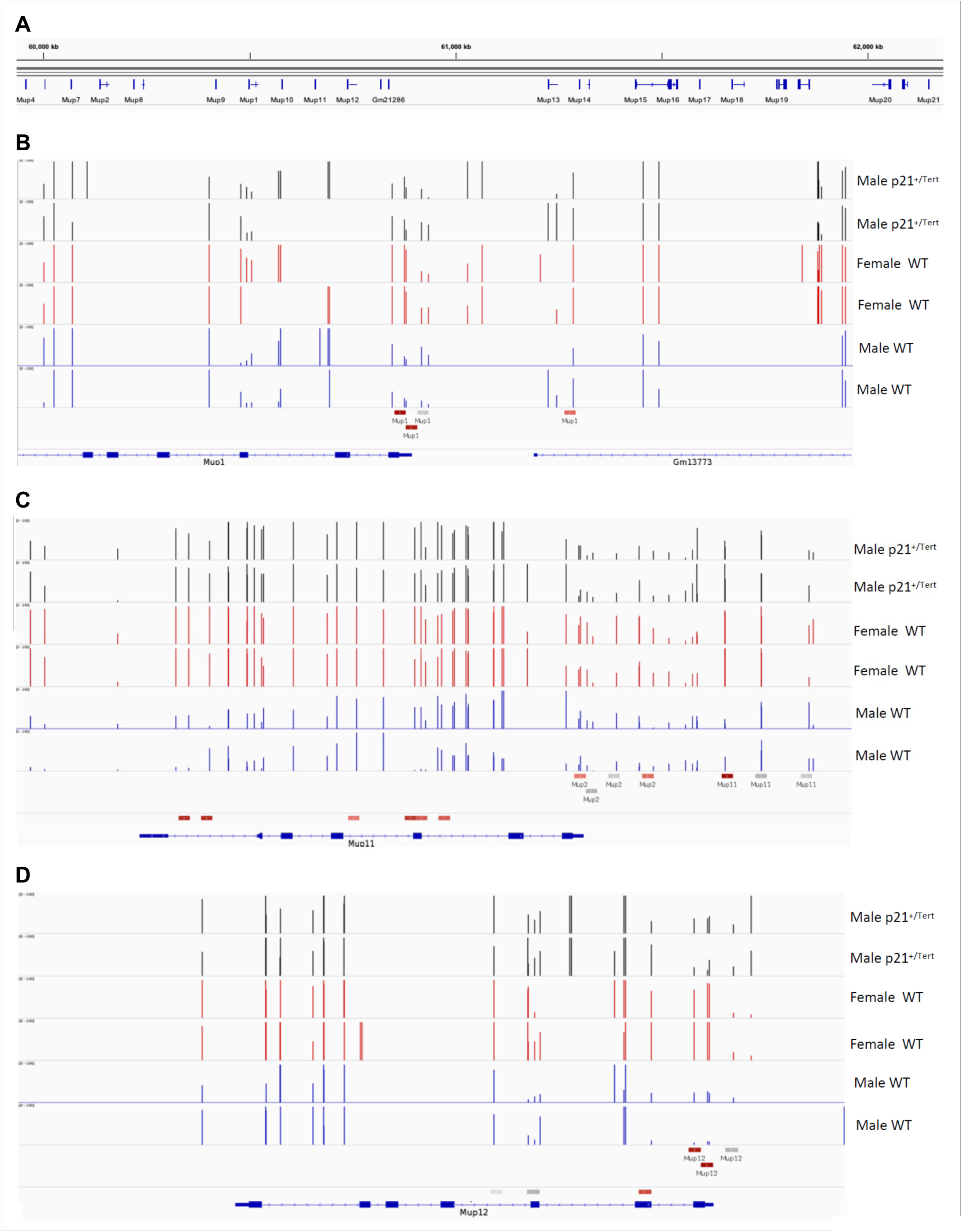
Increased DNA methylation across the Mup gene cluster in the livers of male p21⁺/Tert mice. **A.** Schematic representation of the Mup cluster on Chr4. **B-D.** IGV snapshots of CpG methylation profiles at Mup1 (B), Mup11 (C), and Mup12 (D) in male WT, female WT, and male p21⁺/Tert mice. Two biological replicates are shown per group.

Taken together, our findings suggest that altered GH signaling may contribute, at least in part, to the transcriptional changes observed in the liver of p21^+/Tert^ male mice.

## Discussion

In our previous work, we showed that young mice (4 months old) express low levels of p21 across several tissues, including the lungs, adipose tissue, and liver. We also demonstrated a protective effect of conditional Tert expression in young mice fed a high-fat diet (HFD), a condition in which p21, and consequently Tert, is induced in adipose tissue of obese mice. Unexpectedly, we observed that male p21^+/Tert^ mice, but not female mice, gained weight around 9 months of age, as indicated by an increase in perigonadal and subcutaneous WAT and BAT whitening. This was associated with an increase in lipid droplets in the livers of p21^+/Tert^ male mice. To investigate a possible contributor to the apparent difference between the protective effect of Tert expression in young mice fed a high-fat diet (HFD) and its pro-obesity effect in 9-month-old mice, we analyzed feeding behavior using metabolic cages. Our results indicated a disrupted energy balance marked by increased food intake independent of physical activity suggesting that obesity in p21^+/Tert^ mice is at least in part attributable to their increased food intake. Consistent with their hyperphagic phenotype, the livers of p21^+/Tert^ mice showed increased triglyceride accumulation and altered fatty acid composition, consistent with early hepatic steatosis.

We performed RNA-seq analysis that provides a genome-wide, quantitative view of the hepatic response to p21-driven Tert expression and establishes three linked conclusions. First, the transcriptional response is strongly male-predominant, matching the male specificity of the obesity, steatosis, and behavioral phenotypes. Second, the male response is, to a large extent, a feminization of liver gene expression, quantified here at the level of individual genes, curated pathways, and the genome-wide sex-bias axis. Third, the feminized male liver couples repression of the GH-STAT5B male gene module to induction of lipogenic, PPARalpha-linked, and circadian gene programs, providing a transcriptional framework that connects the steatosis and the circadian-patterned hyperphagia observed in these mice.

The feminization of male p21^+/Tert^ liver is striking in its breadth: nearly one in five male-biased genes was significantly repressed, and the genotype effect anticorrelated with the sex-bias axis across the genome. This pattern is consistent with altered temporal GH-STAT5B signaling, which maintains the male liver transcriptome (Connerney et al. 2017). Continuous GH exposure feminizes male mouse liver (Connerney et al. 2017), as does expression of constitutively active STAT5b (Lau-Corona et al. 2022), and disease-associated STAT5B SH2-domain mutations reprogram hepatic lipid metabolism in a related manner (Lee et al. 2026). Notably, Stat5a, Stat5b, Ghr, Jak2, and Igf1 were themselves unchanged at the mRNA level in every contrast, and Bcl6, which encodes a male-biased transcriptional repressor that enforces the male liver pattern by repressing female-biased genes (Conforto et al. 2012; Zhang et al. 2012), was likewise unchanged in male p21^+/Tert^ vs WT liver. The feminization could therefore reflect altered dynamics or activity of the GH-STAT5B axis (Rampersaud et al. 2023), for example a shift in GH pulse frequency or amplitude or impaired STAT5B activation, rather than reduced expression of the signaling components. It also suggests a possible connection with the promoter hypermethylation observed in male p21^+/Tert^ liver: STAT5B-dependent sex-biased enhancers undergo sex-dependent CpG methylation changes (Hao et Waxman 2021), and loss of pulsatile STAT5B signaling is expected to remodel methylation at these regulatory elements. The repression of 14 Mup genes, among the most strongly male-biased and GH-regulated genes in mouse liver (Knopf et al. 1983; Connerney et al. 2017; Charkoftaki et al. 2019; Penn et al. 2022), provides a candidate transcriptional readout of altered GH-dependent regulation.

Notably, we identified 343 genes with increased methylation and 211 genes with decreased methylation across a region spanning −2000 to +500 bp relative to the transcription start site (TSS), although only a subset of these genes was differentially expressed. Both Tert and p16^Cdkn2a^ were hypermethylated across the −2000 to +500 bp region. In mice, transcriptional activation of Tert has been shown to promote hypermethylation of aging-related genes, including p16^Cdkn2a^ through upregulation of Dnmt3b-mediated promoter hypermethylation (Shim et al. 2024). However, neither *Dnmt1* nor *Dnmt3a* was differentially expressed in any contrast, and *Dnmt3b* was unchanged in male p21^+/Tert^ vs WT liver, suggesting that Tert-mediated methylation changes are unlikely to result from transcriptional upregulation of these DNA methyltransferases.

The induced gene program is consistent with the steatotic phenotype. Srebf1, Pparg, Fasn, and Elovl6 drive de novo lipogenesis and fatty acid elongation, and Cidea, which was induced 37-fold, promotes lipid droplet growth and triglyceride storage. Cidec, which encodes a related lipid-droplet protein and was the most significantly induced gene in male p21^+/Tert^ liver (8.1-fold), was both hypermethylated in its TSS-proximal region and up-regulated (Suppl Fig. 5B). The parallel induction of PPARalpha-linked genes involved in fatty acid oxidation and lipid handling (Abcd2, Pnpla3, Cd36, Me1, Elovl5, Aldh3a2, Fads3, Mgll) may reflect a response to lipid overload, consistent with the accumulation of C16- and C18-containing triglycerides and the shift toward monounsaturated fatty acids detected by lipidomics, although these data do not measure fatty acid oxidation capacity. Cd36 induction may additionally contribute to fatty acid uptake (Wilson et al. 2016). Whether this program is driven directly by the feminized transcriptional state, by the hyperphagia, or by systemic metabolic changes remains to be determined.

The changes in clock-gene expression are notable for their direction and magnitude. Clock-output genes (Dbp, Tef, Bhlhe41, Ciart) and Per3 were strongly induced, while the core activators Arntl and Npas2 were repressed, a combination that is expected to alter the amplitude and phase relationships of hepatic circadian outputs (Bolshette et al. 2023). Because several of the induced output genes are female-biased in WT liver, part of this rewiring is a facet of feminization; however, the magnitude of the changes, and their persistence at 18 months of age, indicate that clock-associated expression differences are present in both age groups. The liver clock communicates bidirectionally with central feeding rhythms (Gachon et al. 2025), and the hyperphagia of male p21+/Tert mice is itself circadian, peaking at ZT12 to ZT16. The induction of Wee1 and Gadd45a alongside the repression of Cdkn1a in males further suggests that escape from p21-dependent G1 arrest is coupled to strengthened G2/M checkpoint control and DNA damage responses (Maya Miles et al. 2018), a combination that may be relevant to the later emergence of hepatocellular carcinoma in this model (Braud et al. 2025).

The sex specificity of the phenotype is mirrored by sexually antagonistic regulation of Cdkn1a itself. Cdkn1a was strongly male-biased in WT liver and was repressed in male p21^+/Tert^ liver but induced nearly 7-fold in female p21^+/Tert^ liver. The repression in males may reflect feedback of the transgene on its own promoter, although p21 allele dosage and differences in cellular composition should also be considered. If p21 induction is protective, for example by restraining cell-cycle progression and senescence-associated metabolic dysfunction, this antagonism could contribute to the sparing of females and is directly testable with the p21 reporter and knockout alleles already available in this model.

Notably, lncRNAs emerged as the majority of differentially expressed genes in every contrast, were extensively sex-biased in WT liver, and feminized in parallel with protein-coding genes. These lncRNAs are essentially unannotated, and their coordinate regulation supports their association with the sex-biased transcriptional program, although their functions remain unresolved. Their functional annotation, and their confirmation from raw count data with expression filtering, are priorities for follow-up work.

### Limitations of the study

In this study, we present the transcriptomes of p21^+/Tert^ mice compared to those of WT mice, rather than to those of p21^+/-^ mice. The p21^+/-^ groups were profiled at n = 2 per sex and differed in strain background; contrasts involving these groups may therefore confound transgene-specific effects and C57BL/6J-vs-6N strain effects. Notably, 81% of the genes differentially expressed in the female p21^+/Tert^ vs p21^+/-^ comparison are not sex-biased in WT liver, a pattern that does not distinguish strain background effects from effects of the *Tert* transgene. We therefore based the core conclusions on the same-strain p21^+/Tert^ vs WT contrasts and used the p21^+/-^ contrasts only as exploratory support. Importantly, WT and p21+/Tert mice also differ at the engineered Cdkn1a allele, so the present design cannot fully separate the consequences of Tert expression from those of altered p21 gene dosage; we therefore describe the phenotype as associated with the p21+/Tert genotype wherever mechanistic attribution matters.

Other limitations qualify these conclusions. Mice in the primary RNA-seq cohort were 9 months of age and livers were collected at a single time of day, so the analysis cannot establish the phase, amplitude, or period of hepatic rhythms, nor loss of rhythmicity; time-series sampling around the clock will be required. The analysis was performed on the filtered set of genes significant in at least one contrast, which precludes genome-wide ranked analyses such as GSEA and means that the background used for over-representation analysis is itself selected on differential expression, furthermore lncRNA fold changes at low abundance can be inflated. Re-analysis from raw counts with sample-level quality control, and integration with the bisulfite-seq data at locus resolution, will address these points.

Another limitation is the difficulty of disentangling the intrinsic effects of Tert on hepatocyte physiology from the overlapping endocrine and metabolic inputs that regulate liver function. The liver is subject to complex endocrine control, integrating signals from insulin, growth hormone, sex steroids, glucocorticoids, and thyroid hormones to coordinate glucose and lipid metabolism (Goldberg et Goldstein 2026). Nevertheless, in the context of the p21^+/Tert^ model, our findings identify the liver as a central site at which telomerase re-expression in p21-positive cells reshapes sex-dependent metabolic regulation. The convergence of hepatic feminization, increased lipogenic gene expression, and altered circadian gene expression defines a metabolic and transcriptional phenotype in middle-aged males that may be relevant to the subsequent, male-predominant development of hepatocellular carcinoma. These findings further highlight GH-STAT5B pulsatility, hepatic circadian output, and p21-mediated feedback as candidate mechanisms for further investigation.

This work lays the foundation for future studies investigating the role of Tert in the central nervous system, particularly in the regulation of hormonal signaling, circadian rhythms, and hypothalamic energy metabolism.

## Legend to Supplemental Tables

**Table S1.** Lipid class and fatty acid quantification.

**Table S2.** RNA-seq analyses of liver samples from the indicated mouse models.

**Table S3.** DNA methylation levels at CpG sites analyzed in the genomic region spanning 2 kb upstream to 500 bp downstream of the transcription start site (TSS).

## Data availability

Bulk RNA-seq and bisulfite sequencing data are currently being submitted to the Gene Expression Omnibus.

## Acknowledgements and Funding

We thank Jean-Charles Graziano from CRCM’s animal facility and the CRCM’s Integrative BioInformatics platform (Cibi). This work was supported by the Agence Nationale de la Recherche (ANR) (Grant THALATEL to VG and FO), the cross-cutting Inserm program on aging (AGEMED), Inserm INTERAGING Program to VG and FO, and NIH grant DK121998 to DJW.

## Author Contributions

V.G. and L.B. designed the study and supervised the project. L.B. conducted the animal studies, characterized age-associated phenotypes in the mouse models, and performed the histological analyses. E.S., M.L., M.B.A., and F.O. performed the metabolic cage studies. L.B., Z.B., and P.B. conducted lipid profiling of liver samples. J.V., M.P., and D.J.W. analyzed the RNA-seq data. J.V. and D.J.W. characterized the feminization of hepatic gene expression. V.G. and D.J.W. wrote the manuscript, with input from L.B.

## Suppl Figures

**Suppl Fig 1.**
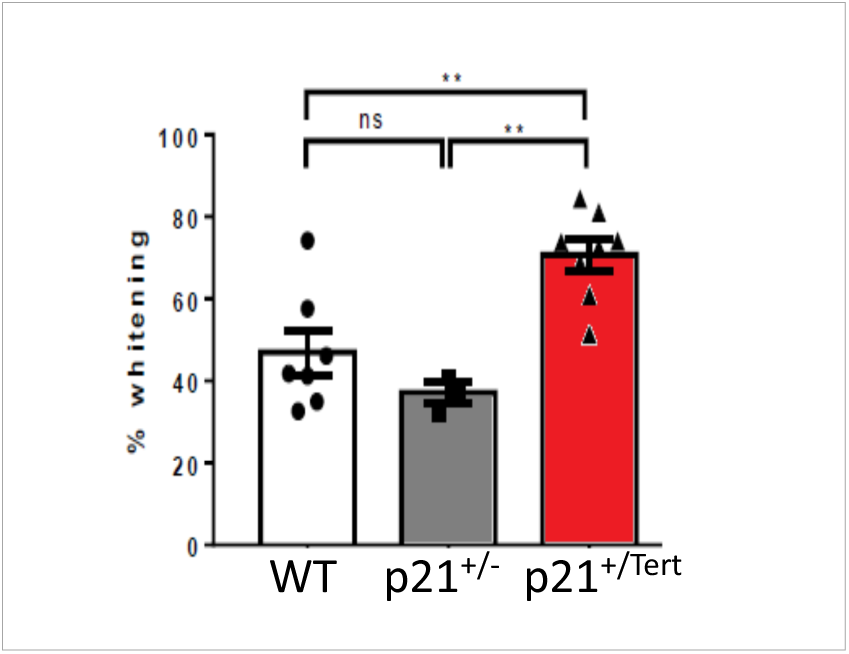
BAT whitening in male p21^+/Tert^ mice. Quantification of the whitened area (% of total BAT area) in 9-month-old male WT, p21^+/-^, and p21^+/Tert^ mice.

**Suppl Fig 2.**
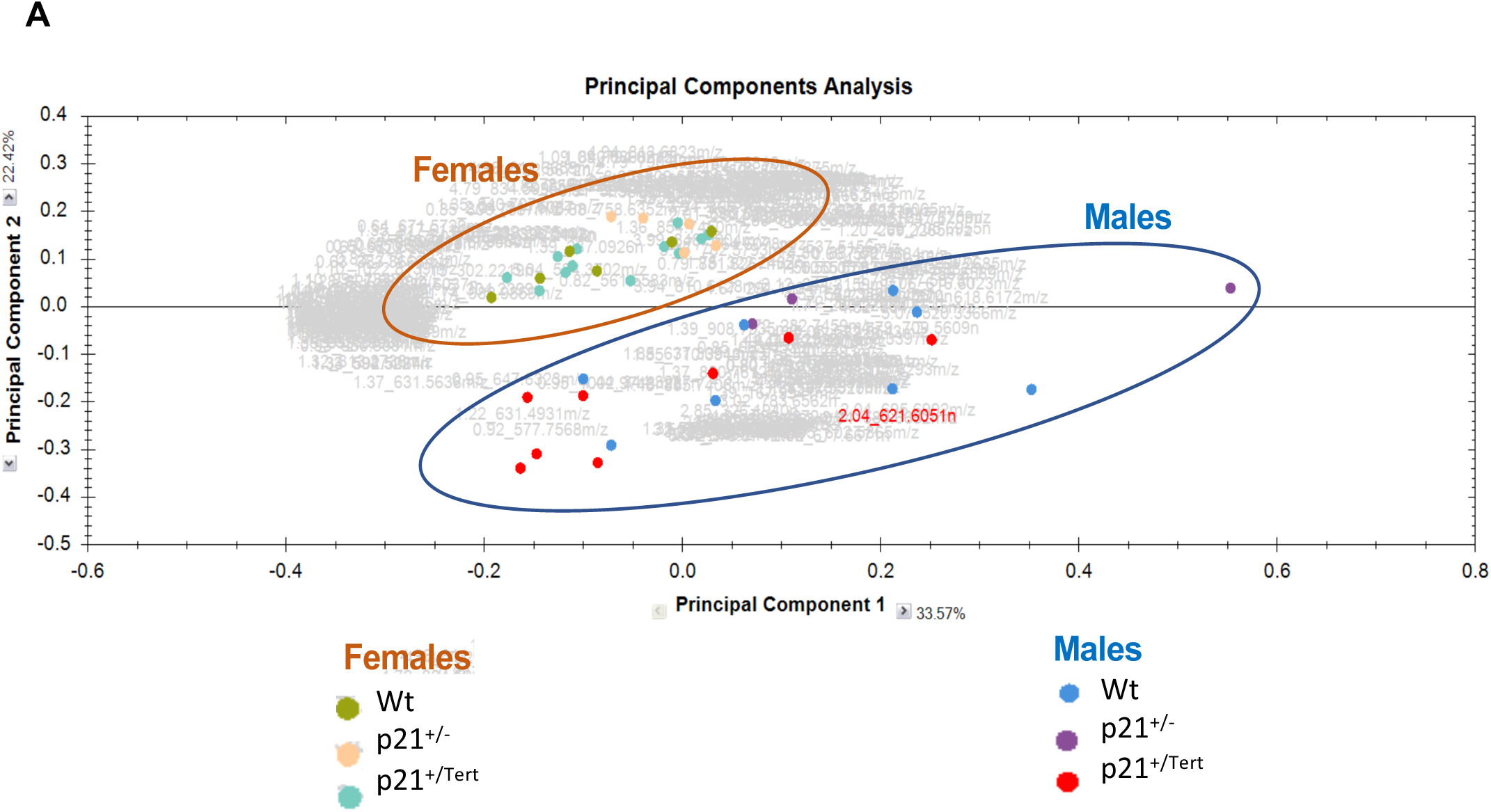
Principal component analysis of liver lipid profiles in male and female WT, p21^+/-^, and p21^+/Tert^ mice. Principal component analysis of liver lipid profiles

**Suppl Fig 3.**
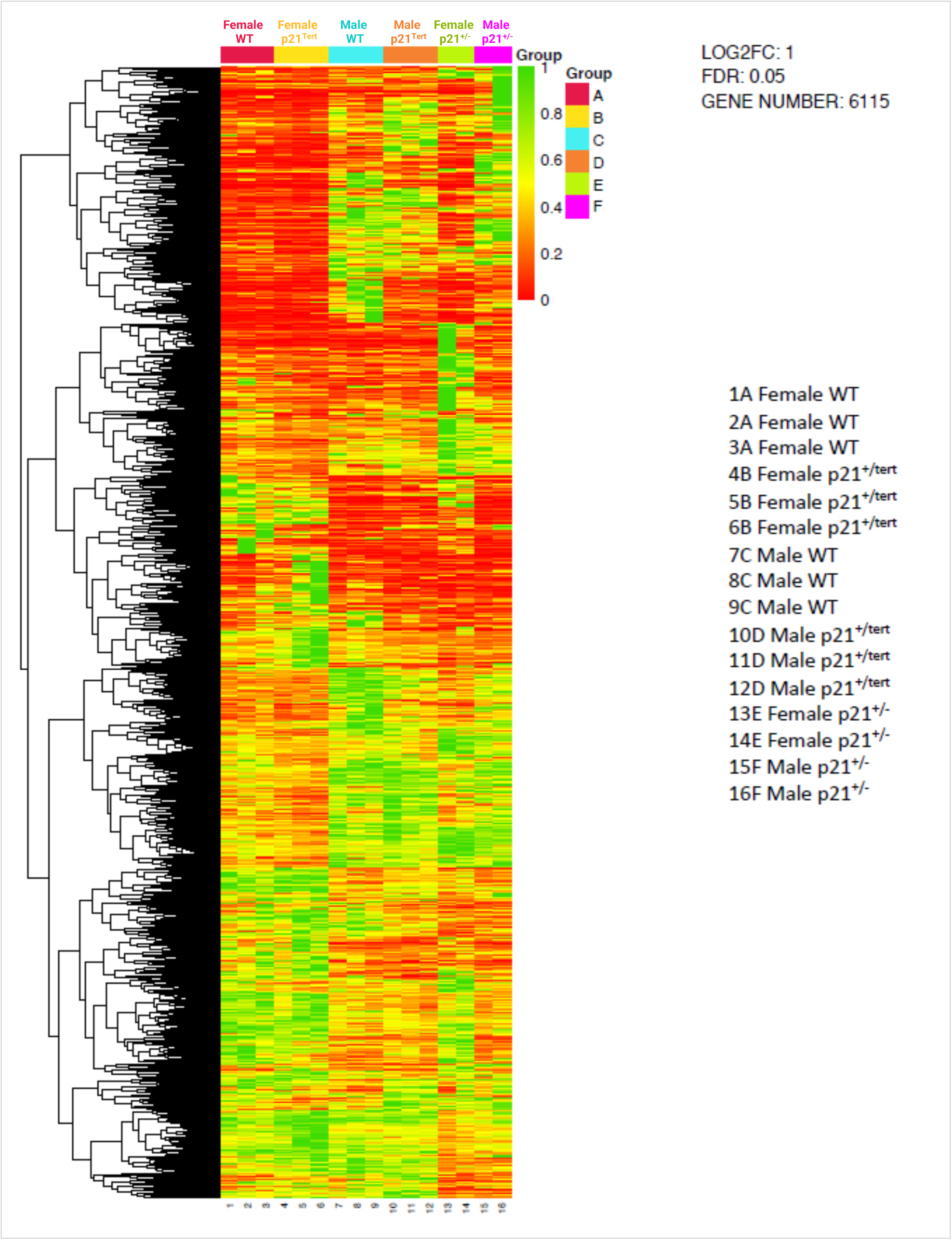
Heatmap showing the expression profiles of differentially expressed genes identified by RNA-seq analysis of the indicated 16 mouse samples. Hierarchical clustering was applied to the set of 6,115 differentially expressed genes (rows); columns represent individual liver samples. Data shown are normalized expression values, scaled for each gene across the 16 samples from 0 to 1, and are color-coded from red (low) to green (high), with intermediate values shown in yellow/orange. The colored bars above the heatmap represent the 6 mouse groups, A through F, listed on the right.

**Suppl Fig 4.**
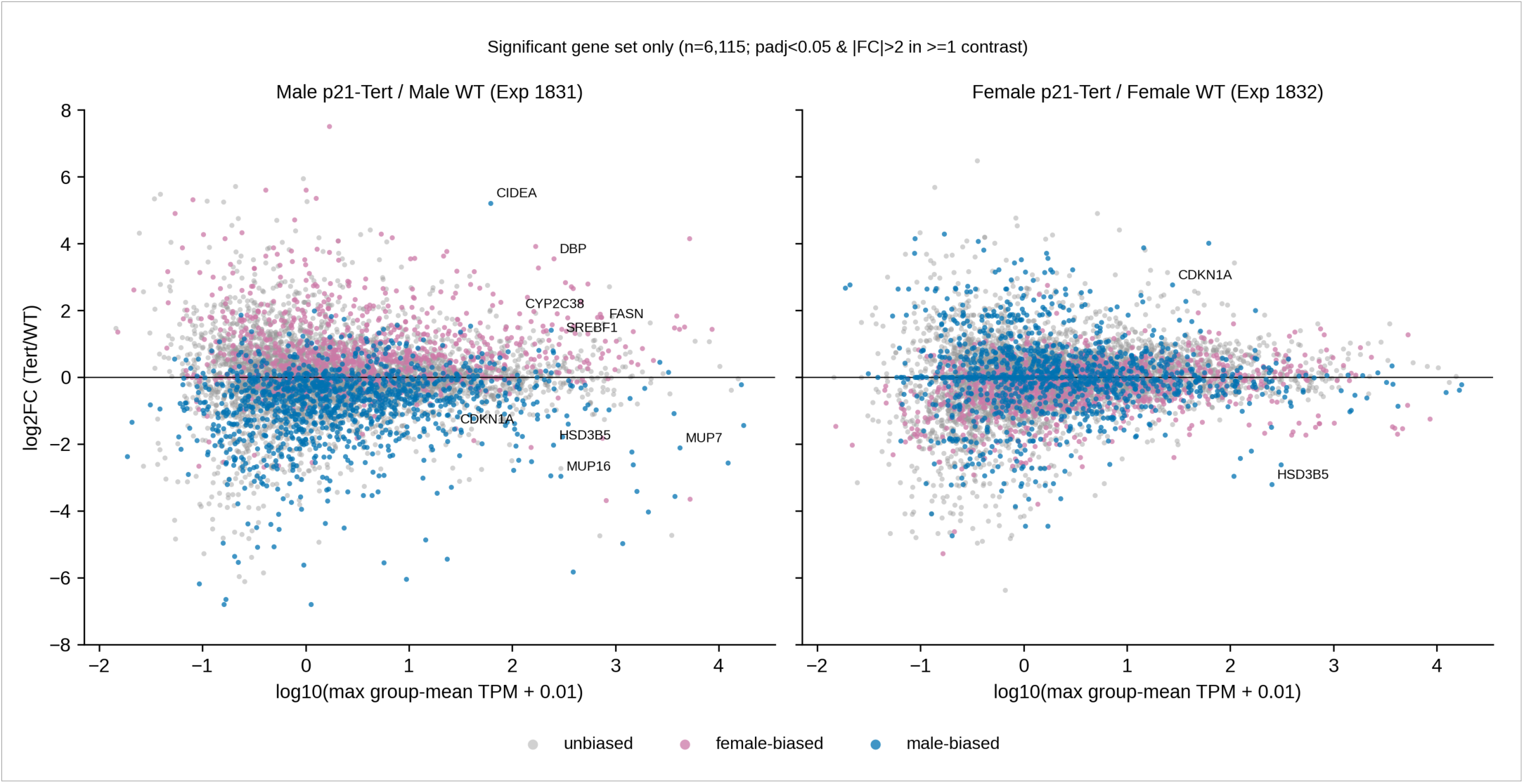
Magnitude and abundance dependence of the transcriptional response to p21-driven Tert expression. MA-style plots of log2 fold change (p21^+/Tert^ vs WT) against log10(maximum group-mean TPM + 0.01) for males (left, Exp 1831) and females (right, Exp 1832), shown for the 6,115 genes significant in at least one contrast. Points are colored by WT sex-bias class (male-biased, blue; female-biased, pink; unbiased, grey); selected genes are labeled.

